# Analysis of semi-extractable RNAs in endothelial cells reveal a network of intron-retained mRNAs in nuclear speckles that respond to hypoxia

**DOI:** 10.64898/2026.12.07.771763

**Authors:** María Clara Hernández Cañás, Jonas Busam, Mario Keller, Daniela Homann, Timur Makarov, Ritaja Chattopadhyay, Camila de Oliveira Freitas Machado, Lambert Moyon, Annalisa Marsico, Michaela Müller-McNicoll, Kathi Zarnack

## Abstract

In eukaryotic cells RNA processing is compartmentalized by nuclear bodies. Which transcripts associate with these structures, what drives their distinct subnuclear localization and how this changes during stress remain less well understood. Here, we address this question by investigating semi-extractable RNAs in human endothelial cells under normoxic and hypoxic conditions. These RNAs are inefficiently recovered by conventional extraction methods due to their strong association with ribonucleoprotein assemblies, which is a hallmark of nuclear body-associated RNAs. We identify thousands of semi-extractable RNAs (SE-RNAs) and uncover a predominant population of transcript isoforms harboring semi-extractable retained introns (SE-RIs). By integrating transcriptomic, spatial, and RBP-binding datasets, we find that SE-RIs preferentially associate with nuclear speckles and exhibit slow splicing kinetics, whereas other introns within the same genes are processed rapidly. SE-RIs display distinct sequence features, high evolutionary conservation, and preferential binding of spliceosomal proteins. We uncover that conventional RNA extraction drastically underestimates changes in intron retention in hypoxia. Together, our findings identify a new class of semi-extractable intron-retained mRNAs in endothelial cells and suggest that a network of SE-RIs contribute to the spatial organization of RNA processing and gene expression in nuclear speckles.

**Highlights:**

- Semi-extractable RNA profiling reveals a hidden population of intron-retention transcripts.
- Transcripts with semi-extractable retained introns (SE-RIs) preferentially associate with nuclear speckles.
- SE-RIs exhibit distinct sequence features and splicing kinetics.
- Conventional RNA extraction underestimates hypoxia-associated changes in RNA processing.

## Introduction

RNA processing and subcellular localization are tightly coordinated to ensure accurate gene expression. Following transcription, precursor messenger RNAs (pre-mRNAs) undergo splicing and other processing steps before their export to the cytoplasm. These processes are spatially organized within the nucleus, which contains several membrane-less compartments, RNA–protein condensates that are harbor specific RNAs and RNA-binding proteins (RBPs) (Chin Sang *et al*, 2026). Among these, nuclear speckles are prominent nuclear bodies enriched in splicing factors and other proteins involved in RNA processing (Faber *et al*, 2022; Ilık & Aktaş, 2022; Ventura-Gomes *et al*, 2026). Multiple studies have revealed that nuclear speckles are closely associated with actively transcribed genomic regions and may facilitate RNA processing, including post-transcriptional splicing (Barutcu *et al*, 2022; Bhat *et al*, 2024; Chen *et al*, 2018; Wu *et al*, 2024). However, the mechanisms determining which transcripts associate with nuclear speckles remain incompletely understood.

One challenge in characterizing RNA–protein condensates is that conventional extraction methods may fail to recover transcripts tightly associated with proteins or ribonucleoprotein assemblies. Such transcripts have been termed semi-extractable RNAs, as their recovery can be enhanced by heating cell lysates prior to RNA extraction (Chujo *et al*, 2017; Zeng *et al*, 2023) PMID: 36384963. Semi-extractability thereby provides an opportunity to identify RNA populations associated with different nuclear bodies.

The organization of nuclear speckles changes in response to cellular stress. Hypoxia, a condition of reduced oxygen availability associated with ischemia and cardiovascular disease, induces extensive changes in gene expression and alternative splicing (de Oliveira Freitas Machado *et al*, 2023; Weigand *et al*, 2012). Beyond transcriptional regulation, hypoxia also affects the organization of nuclear speckles and the distribution of splicing factors. We previously demonstrated that hypoxia-induced nuclear speckle dispersal promotes widespread exon skipping and contributes to the adaptation of endothelial cells to reduced oxygen availability (de Oliveira Freitas Machado *et al*., 2023). These observations raise the question of whether hypoxia also alters the population of RNAs associated with nuclear speckles.

Here, we systematically characterize semi-extractable RNAs in human endothelial cells. We identify a substantial population of intron-retaining transcripts that is largely overlooked by conventional RNA extraction and show that these transcripts preferentially associate with nuclear speckles. By integrating public transcriptomic, spatial, and RBP-binding datasets, we demonstrate that semi-extractable retained introns exhibit distinct splicing kinetics, sequence features, evolutionary conservation, and interactions with spliceosomal proteins. Finally, we show that conventional RNA extraction underestimates hypoxia-associated changes in intron retention and identify a subset of slowly spliced semi-extractable introns whose hypoxia regulation is exclusively detected in the heated fraction. Together, our findings reveal a previously underappreciated relationship between intron retention, RNA semi-extractability, and nuclear speckle association under normal and stress conditions.

## Results

### Identification of semi-extractable RNAs in endothelial cells

RNA–protein condensates play important roles in RNA processing and regulation, yet their RNA composition in human endothelial cells remains largely unknown. To gain insights into the associated RNAs, we systematically identified semi-extractable RNAs (SE-RNAs) in human umbilical vein endothelial cells (HUVEC) using a protocol established by Chujo et al. (2017) (Chujo *et al*., 2017). Semi-extractability refers to the inefficient recovery of certain RNAs by standard acid guanidinium thiocyanate–phenol–chloroform extraction methods using reagents such as TRIzol, presumably due to their strong association with proteins that drags these RNAs into the organic phase. Heating TRIzol lysates (55°C for 10 min) prior to RNA extraction denatures bound proteins and thereby frees the semi-extractable fraction enabling their recovery and identification through comparison with the soluble fraction in non-heated control samples (**Fig. 1A**). To minimize the contribution of nascent transcripts that might appear semi-extractable due to their association with chromatin, we focused on polyadenylated (poly(A)+) RNAs, thereby enriching for transcripts that have completed transcription and undergone 3′-end processing.

**Figure 1.**
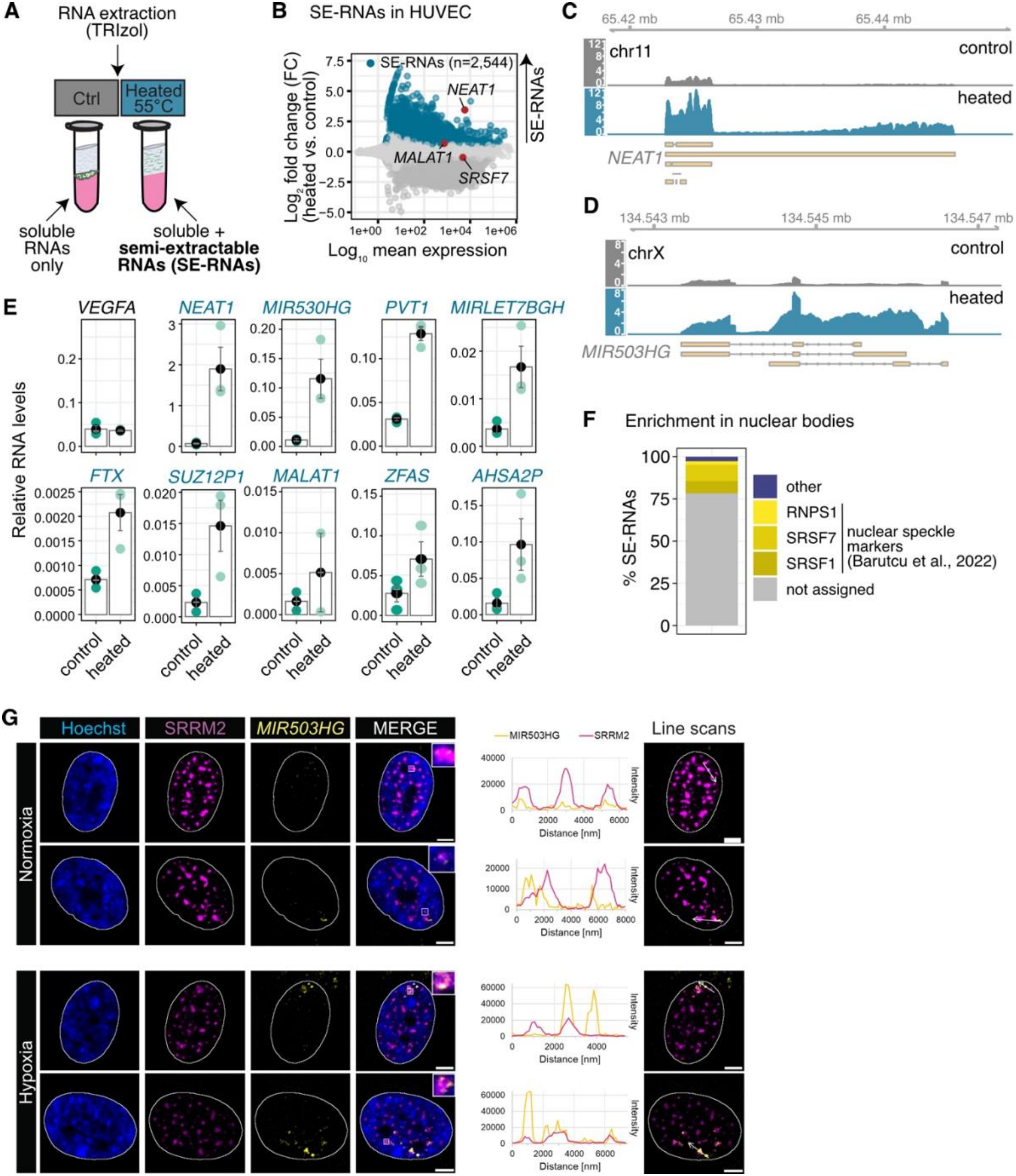
Endothelial cells harbor thousands of semi-extractable RNAs. **(A)** Overview of experiment to capture semi-extractable RNAs (SE-RNAs). RNA–protein condensates trapped in organic phase are attained after heating TRIzol lysates to 55°C for 10 min. **(B)** Differential analysis (DESeq2) identifies 2,544 SE-RNAs in HUVEC that are significantly enriched in heated over control samples (log_2_-transformed fold change [log2FC] > 1, adjusted *p* value < 0.05; highlighted in turquois). **(C,D)** Normalized read coverage for SE-RNAs *NEAT1* (C) and *MIR503HG* (D) in poly(A)+ RNA-seq data from heated and control conditions. **(E)** RT-PCR for one soluble RNA (*VEGFA*, black) and nine SE-RNAs (turquois) in heated and control poly(A)+ RNA samples from HUVEC (normoxia). Data are shown as mean and standard deviation (*n*=3 biological replicates). **(F)** Overlap of SE-RNAs with local transcriptome of nuclear bodies detected by APEX2-seq (Barutcu *et al*., 2022). **(G)** Co-localization by RNA fluorescence *in situ* hybridization (RNA-FISH) for *MIR503HG* and immunofluorescence (IF) staining for nuclear speckle marker SRRM2 in HUVEC grown in normoxia (21% O_2_) and hypoxia (0.2% O₂, 24 h). Line scans (right) show co-localization of both signals.

Using HUVEC grown under control conditions, we performed poly(A)+ RNA sequencing of heated and control samples, with three biological replicates per condition. Differential analysis using DESeq2 identified 2,544 genes showing significantly increased RNA recovery after heating (log_2_-transformed fold change [log2FC] > 1, adjusted *p* value < 0.05), which we hereafter refer to as semi-extractable RNAs (SE-RNAs, **Fig. 1B**). Examples included the long non-coding RNAs *NEAT1*, the structural scaffold of paraspeckles (Ingram & Fox, 2024), and the microRNA host gene *MIR503HG* (Monteiro *et al*, 2021) (**Fig. 1C, D**). Genes without significant enrichment were classified as soluble RNAs. One soluble (*VEGFA*) and nine semi-extractable RNAs were validated by quantitative RT-PCR (**Fig. 1E**). These findings indicate that a substantial fraction of the endothelial cell transcriptome resides in protein–RNA condensates and is inefficiently recovered by conventional RNA extraction methods.

To investigate the subcellular distribution of SE-RNAs, we integrated spatial transcriptome data generated by APEX2-mediated proximity labeling (APEX2-seq) in HEK293 cells (Barutcu *et al*., 2022). This approach enables the identification of RNAs associated with distinct nuclear compartments, including nuclear speckles, PML bodies, and the nucleolus, by means of APEX2 fused to selected marker proteins. A substantial fraction of SE-RNAs were generally enriched in the nucleus compared to the cytoplasm, indicating that these SE-RNAs may reside in nuclear RNA–protein condensates, also referred to as nuclear bodies. Of the 2,544 SE-RNAs, 552 localized to at least one of the seven tested nuclear bodies. Nuclear speckles represented the largest group, containing 482 SE-RNAs (18.9% of all SE-RNAs), whereas smaller subsets were associated with the nucleolus (10, 0.4%) or PML bodies (5, 0.2%) (**Fig. 1F**). Nonetheless, a substantial fraction of SE-RNAs could not be assigned to any of the investigated nuclear bodies, suggesting that these transcripts are either endothelial cell-specific or that semi-extractability reflects also associations with other assemblies.

We selected *MIR503HG,* which was shown to prevent endothelial-to-mesenchymal transition (Monteiro *et al*., 2021) to validate the association of SE-RNAs with nuclear speckles. Using RNA fluorescence *in situ* hybridization (RNA-FISH) coupled with immunofluorescence (IF) with antibodies against the marker protein SRRM2 (Ilik *et al*, 2020) and line scans we observed that *MIR503HG* foci indeed overlapped completely or partially with the SRRM2 signal in normoxic conditions (**Fig. 1G**; see inset). Interestingly, *MIR503HG* signal increased substantially in hypoxic conditions (0.2% O₂, 24 h), and now a complete overlap with nuclear speckles was observable (**Fig. 1H**).

Together, these findings establish a broad catalogue of semi-extractable RNAs in human endothelial cells and reveal their association with distinct nuclear assemblies, particularly nuclear speckles.

### Intron retention is a hallmark of semi-extractable transcripts

Given the large population of SE-RNAs in HUVEC, we next asked whether specific transcript isoforms are preferentially enriched in the semi-extractable fraction. To address this, we analyzed differential alternative splicing between heated and non-heated samples using MAJIQ (Aicher *et al*, 2026). Strikingly, retained introns were by far the most prevalent alternative splicing event enriched after heating, substantially exceeding all other types of alternative splicing (difference in relative isoform abundance [ΔPSI] > 5%, probability [P] > 0.9; **Fig. 2A**). To investigate this in greater detail, we used IRFinder-S (Lorenzi *et al*, 2021) combined with a coverage-based quantification approach, and identified 4,014 introns showing significantly different retention levels between heated and non-heated samples (**Fig. 2B**). Most of the introns (4,003, 99.7%) showed increased retention after heating, indicating that intron-retaining isoforms are preferentially recovered from the semi-extractable fraction (**Fig. 2B**). We hereafter refer to these enriched introns as semi-extractable retained introns (SE-RIs). Notably, 3,551 SE-RIs (88.8%) were present to more than 75% in the semi-extractable fraction (**Fig. 2C**), and 3,436 SE-RIs (85.8%) showed no detectable retention in non-heated samples (IR < 0.05, **Fig. 2D**), suggesting that these intron-retaining isoforms are largely missed by conventional RNA extraction.

**Figure 2.**
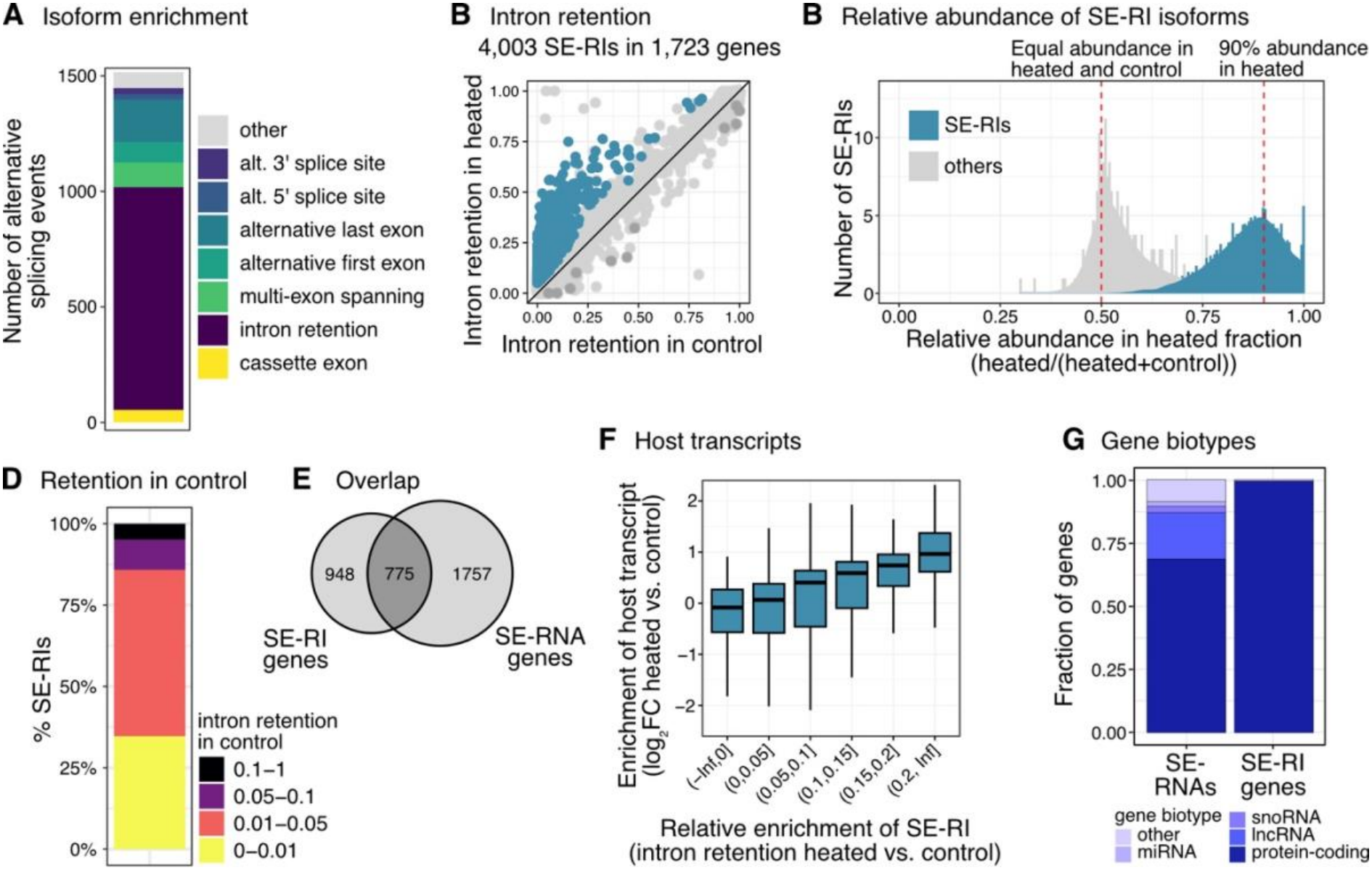
Intron retention is a hallmark of semi-extractable transcript isoforms. **(A)** Alternative splicing events (MAJIQ) that differ significantly between heated and control samples (difference in relative isoform abundance [ΔPSI] > 5%, probability [P] > 0.9). **(B)** 4,003 semi-extractable retained introns (SE-RIs) are significantly enriched in heated over control samples (*p* value ≤ 0.05, absolute difference in IR [|ΔIR|| ≥ 0.05, IRFinder-S). **(C)** Relative abundance of SE-RIs and other introns in the same genes in heated over control (intron retention in heated/[heated+control]). Red dashed lines mark positions of equal abundance (left) and 90% abundance in heated (right). **(D)** Intron retention levels (binned) of SE-RIs in soluble fraction (control). **(E)** Overlap of SE-RNA and SE-RI genes. **(F)** Comparison of enrichment of SE-RIs and host transcripts in heated over control. **(G)** Gene biotypes of SE-RNA and SE-RI genes.

Interestingly, gene-level and intron-level analyses identified partially distinct RNA populations. Comparing genes containing SE-RIs with the SE-RNAs identified by gene-level analysis revealed that only 775 genes were identified by both approaches, whereas a substantial fraction showed either gene-level semi-extractability (55.0%) or enrichment of individual retained introns (69.4%), but not both (**Fig. 2E**). Nevertheless, the degree of semi-extractability of SE-RIs positively correlated with increased recovery of their host transcripts (**Fig. 2F**). These findings indicate that semi-extractability can affect overall transcript recovery or selectively enrich specific intron-retaining isoforms. Consistent with these differences, the two groups showed distinct gene biotype distributions. Whereas 31.4% of genes identified as SE-RNAs encoded lncRNAs or other non-coding RNAs, nearly all genes containing SE-RIs were protein-coding (99.4%; **Fig. 2G**). This suggests that intron retention may represent a particular determinant of semi-extractability among protein-coding transcripts.

In essence, our findings identify intron retention as a prominent feature of semi-extractable transcripts and reveal a substantial population of intron-retaining isoforms of protein-coding genes that is largely overlooked by conventional RNA extraction methods.

### SE-RI transcripts preferentially associate with nuclear speckles

Having identified SE-RIs as a hallmark of semi-extractable transcripts, we next investigated their subnuclear localization using the APEX2-seq data (Barutcu *et al*., 2022). Strikingly, 2,285 SE-RIs (57.0%) showed strong enrichment in nuclear speckles, consistently supported by all three nuclear speckle markers SRSF1, SRSF7, and RNPS1, whereas relatively few were associated with other nuclear bodies (**Fig. 3A, B**). Notably, other introns from the same transcripts were not detected in nuclear speckles to a similar extent, arguing against a general accumulation of pre-mRNAs. These findings suggest that nuclear speckles represent a major site of accumulation for transcripts containing SE-RIs.

**Figure 3.**
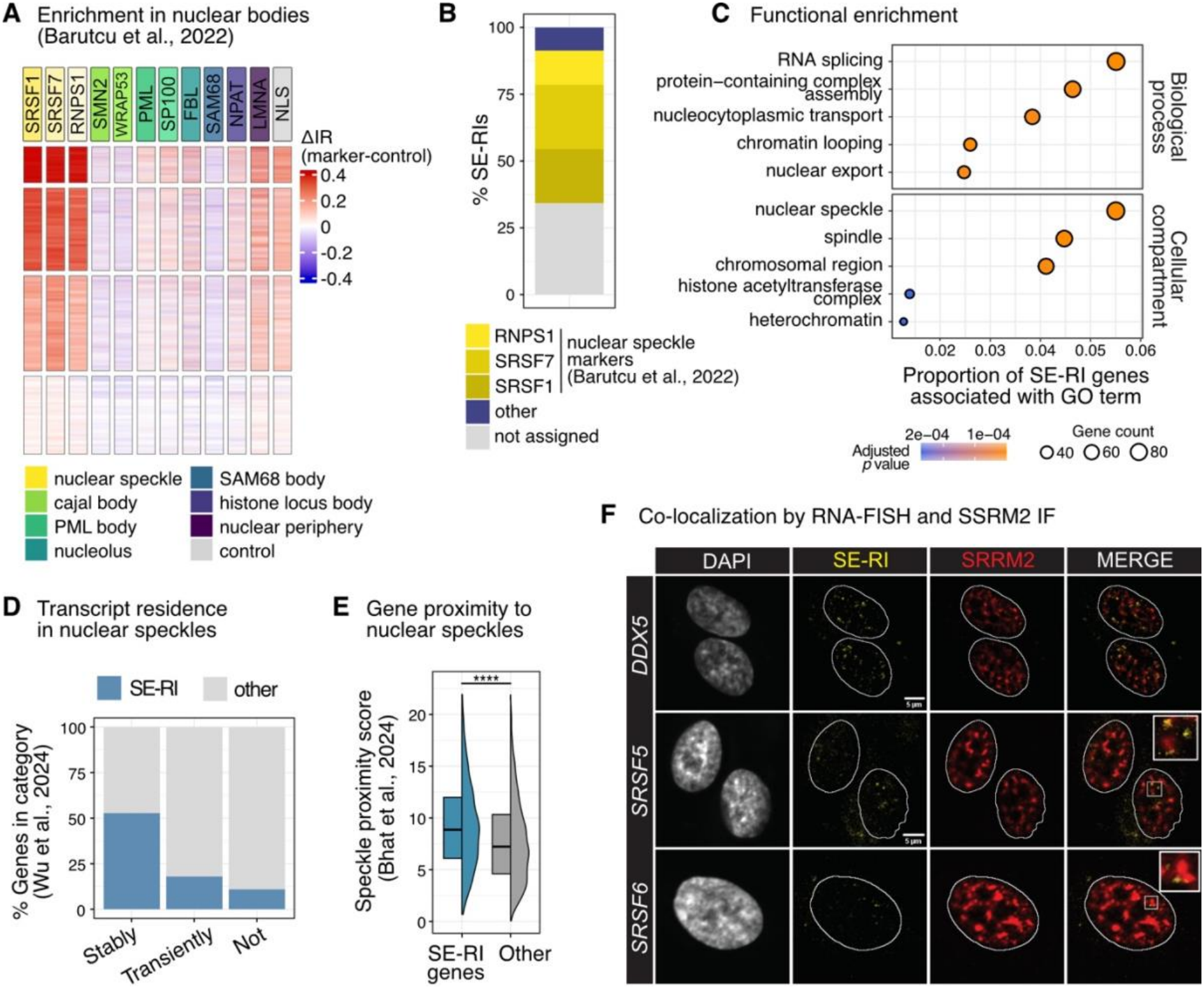
SE-RI transcripts are associated with nuclear speckles. **(A)** Difference in retention levels (ΔIR) of SE-RIs in transcripts associated with marker proteins (top) of seven nuclear bodies (bottom) based of APEX2-seq (Barutcu *et al*., 2022). Rows sorted using *k*-means clustering (*k*=4). **(B)** Overlap of SE-RNAs with local transcriptome of nuclear bodies in (A). **(C)** Gene Ontology (GO) analysis shows enrichment of biological processes and cellular compartments for proteins encoded by SE-RI genes. Dot size and color indicate number of genes associated with each GO term and adjusted *p* value, respectively. **(D)** Percentage of SE-RIs among stably, transiently and not nuclear speckle-enriched genes defined by ARTR-seq (Wu *et al*., 2024). **(E)** Speckle proximity scores defined by RD-SPRITE (Bhat *et al*., 2024) of SE-RI genes and other genes. **** *p* value < 0.0001, two-sided ANOVA with Tukey post-hoc test. **(F)** RNA-FISH for SE-RIs in *DDX5*, *SRSF5* and *SRSF6* combined with IF staining for SRRM2 in HUVEC in normoxia.

Gene Ontology (GO) analysis showed that the proteins encoded by the SE-RI-containing genes were strongly enriched for functions in RNA splicing and mRNA processing and among nuclear speckles residents themselves, including the splicing regulators SRRM2, SRSF5, and SRSF7 (**Fig. 3C**). Thus, semi-extractability of SE-RIs may contribute to the regulation of RNA-processing factors and nuclear speckle components, potentially providing a mechanism for autoregulatory feedback.

To further investigate this association, we integrated data from ARTR-seq, an *in situ* reverse transcription-based approach that identifies RNAs in proximity to the nuclear speckle markers SRRM2 and SON (Wu *et al*., 2024). Of the 578 transcripts classified as stably enriched in nuclear speckles by ARTR-seq, 305 (52.8%) also contained at least one SE-RI (**Fig. 3D**). In contrast, the overlap was substantially lower for transiently nuclear speckle-enriched (18.0%) and non-enriched transcripts (10.9%). These results independently support a preferential association of SE-RI-containing transcripts with nuclear speckles, particularly among RNAs showing stable nuclear speckle enrichment. Moreover, several recent studies reported that nuclear speckle-associated splicing is associated with spatial proximity of the encoding genes (Bhat *et al*., 2024; Song *et al*, 2026; Wu *et al*., 2024). To address this, we used published RD-SPRITE data, which provide information about the spatial organization of chromatin relative to nuclear compartments (Bhat *et al*., 2024). Indeed, genes containing SE-RIs showed significantly higher nuclear speckle proximity than control genes (**Fig. 3E**), suggesting a potential relationship between chromatin organization and the subnuclear distribution of these RNAs.

To validate the localization to nuclear speckles, we performed RNA-FISH with probes against the SE-RI in *DDX5* (intron 11) combined with IF staining of SRRM2. Consistent with the transcriptome-wide analyses and previous reports (Barutcu *et al*., 2022), the SE-RI isoform of *DDX5* was associated with nuclear speckles (**Fig. 3F**).

Overall, the complementary transcriptomic, genomic, and imaging approaches support that SE-RI-containing transcripts preferentially localize to nuclear speckles. This association raises the possibility that intron retention is linked to the spatial organization of RNA processing within the nucleus.

### SE-RIs exhibit distinct splicing kinetics and are associated with nuclear RNA degradation

The accumulation of SE-RIs in nuclear speckles raised the question of whether these introns are subsequently removed by splicing, whether the corresponding transcripts are degraded or whether they remain stored in the nucleus for an extended period. To test this, we first compared the SE-RIs to other introns within the same transcripts. Strikingly, while the SE-RIs showed substantial retention, most other introns in the same transcripts were largely spliced out in the semi-extractable fraction, indicating that intron retention is highly selective (**Fig. 4A**). Generally, most transcripts harbored only one or two SE-RIs which commonly lay towards the end of transcripts, often constituting the last introns that were unspliced in the semi-extractable isoforms (**Fig. 4B, C**).

**Figure 4.**
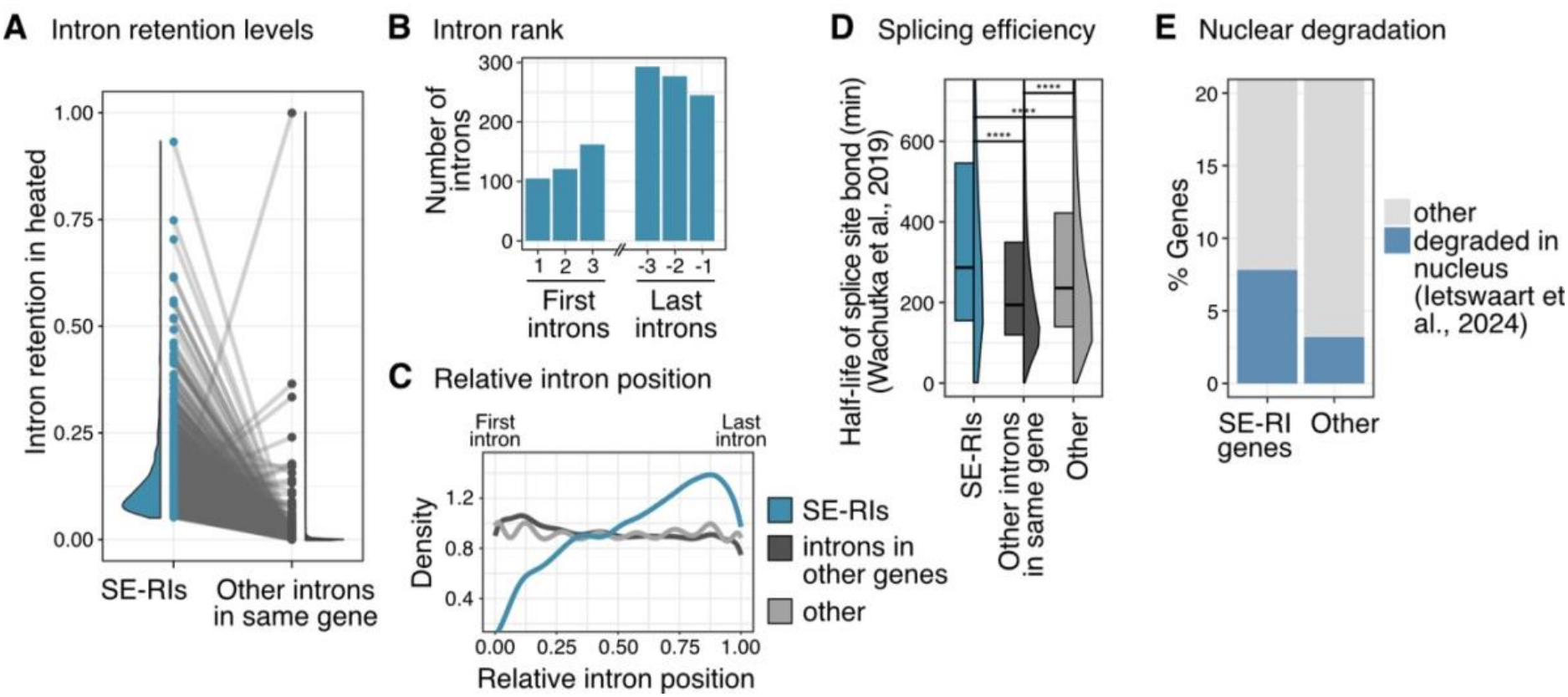
SE-RIs occur towards transcript ends and exhibit slow splicing kinetics. **(A)** Intron retention levels for SE-RIs compared to mean of all other introns of same gene (connected by lines). Half-violin plots show distribution of values. **(B)** Number of SE-RIs occurring in first three (+1, +2, +3) and last three positions (−3, -2, -1) of host transcripts for SE-RIs (turquois, top) and random introns in other genes (grey, bottom). **(C)** Relative position of introns within transcript (0=start, 1=end) shown for SE-RIs (turquois), other introns in same gens (dark grey) and randomly selected other introns (light grey). **(D)** Splicing efficiency measured as half-life of splice site bonds from TT-seq data (Wachutka *et al*., 2019) for intron categories as in (C). **** *p* value < 0.0001, two-sided ANOVA with Tukey post-hoc test. **(E)** Fraction of SE-RI genes predicted to undergo nuclear degradation according to RNA flow data (Ietswaart *et al*., 2024).

To investigate this further, we integrated published transcriptome-wide measurements of splicing kinetics obtained from transient transcriptome sequencing (TT-seq) (Wachutka *et al*, 2019). Consistent with their preferential retention, SE-RIs were spliced more slowly than introns from control genes (**Fig. 4D**). Intriguingly, other introns within the same genes showed significantly faster splicing kinetics than introns from control genes. Thus, SE-RIs are characterized by particularly slow splicing within transcripts whose remaining introns tend to be processed rapidly. Together with their preferential association with nuclear speckles, these observations suggest a potential relationship between selective intron retention, splicing kinetics, and the spatial organization of RNA processing.

To explore whether the SE-IR transcripts are eventually degraded in the nucleus, we integrated published TimeLapse-seq data (Ietswaart *et al*, 2024) that identified transcripts predicted to undergo nuclear degradation (PUNDs) based on metabolic labeling combined with purification of distinct RNA populations. Genes containing SE-RIs were approximately twice as likely to be associated with nuclear degradation than control genes (7.8%; **Fig. 4E**). Nevertheless, the majority of SE-RI-containing genes were not classified as nuclear degradation targets, suggesting that they are normally protected inside nuclear speckles and only a small subset of these transcripts is routed for nuclear degradation.

Together, these findings reveal that SE-RIs are distinguished by slow splicing kinetics, while other introns in the same genes tend to be processed more rapidly. Their association with nuclear speckles and the increased prevalence of nuclear degradation among their host genes suggest that SE-RIs may be linked to distinct pathways of nuclear RNA processing and turnover.

### SE-RIs exhibit distinct sequence features and increased evolutionary conservation

We next investigated whether SE-RIs share specific sequence features that distinguish them from other introns. For comparison, we used other introns of the same genes as well as a size-matched set of randomly selected introns from expressed genes without SE-RIs. Consistent with known features of nuclear speckle-associated splicing (Barutcu *et al*., 2022; Wen *et al*, 2026; Wu *et al*., 2024), SE-RIs were significantly shorter than introns of both control sets (**Fig. 5A**). In contrast, their host transcripts did not differ in their overall length (**Fig. S1A**). Moreover, SE-RIs exhibited significantly weaker 5′ and 3′ splice sites than other introns (**Fig. 5B, S1Bx**), which may contribute to their delayed processing.

**Figure 5.**
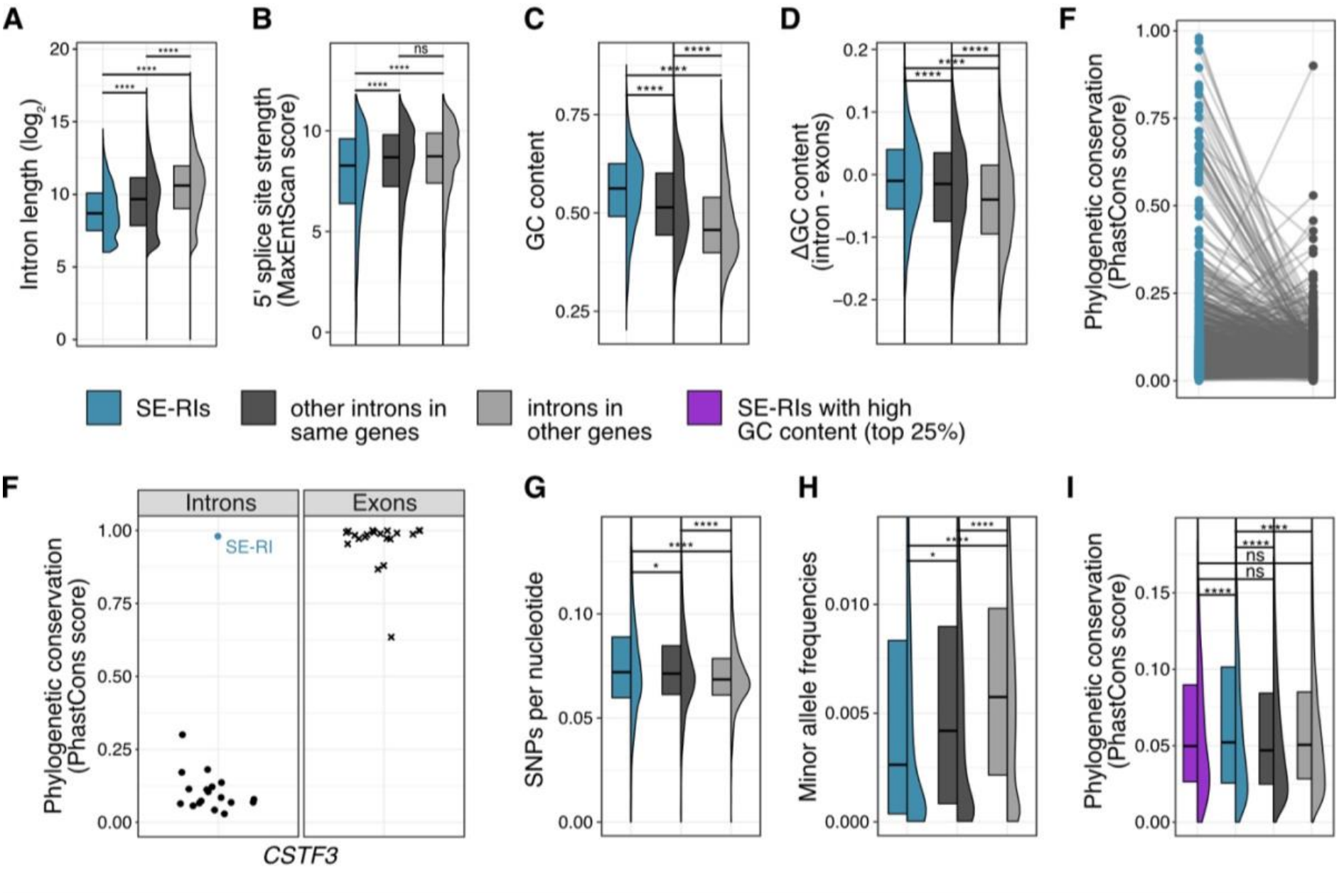
SE-RIs exhibit distinct sequence features and increased evolutionary conservation. **(A)** Intron lengths (log_2_) of SE-RIs (turquois), other introns in the same genes (dark grey), and introns in other genes (light grey). **(B)** 5’ splice site strength (MaxEntScan score). **(C)** GC content. **(D)** Exon–intron GC architecture measured as ΔGC content of intron and neighboring exons. **(E)** Comparison of hylogenetic conservation (PhastCons score) of SE-RIs vs. other introns of same genes (connected by lines). **(F)** Phylogenetic conservation of introns and exons of *CSTF3*. SE-RI highlighted in turquois. **(G)** Single nucleotide polymorphisms (SNPs) per nucleotide. **(H)** Minor allele frequencies of SNPs in (G). **(I)** Phylogenetic conservation of SE-RIs with high GC content (top 25%, purple), all SE-RIs (turquois), other introns in the same genes (dark grey), and introns in other genes (light grey). All significance tests were performed using two-sided ANOVA with Tukey post-hoc test. * *p* value < 0.05, **** *p* value < 0.0001, ns, not significant.

We next investigated their nucleotide composition. We found that the GC content of SE-IRs was significantly higher than in control introns and almost equal to the neighboring exons (**Fig. 5C, D**). Indeed, such a relatively uniform GC distribution across exon–intron boundaries has previously been described as levelled GC architecture and associated with intron retention (Tammer *et al*, 2022). Consistent with this observation, SE-RIs also contained fewer repetitive sequences, with 59.6% exhibiting less than 5% repeat coverage, compared with 44.1% and 29.0%, respectively, in the two control groups (**Fig. S1C**).

To assess whether SE-RIs are subject to evolutionary constraints, we compared their sequence conservation across 100 vertebrate species (PhastCons score) (Siepel *et al*, 2005). SE-RIs showed significantly higher conservation than other introns in either control group (**Fig. 5E**). Notably, 75 SE-RIs exhibited mean PhastCons scores > 0.5, referred to as ultra-conservation (Farhangmehr *et al*, 2026). One example is *CSTF3*, which contained a highly conserved SE-RI with a PhastCons score of 0.98, comparable to the conservation of neighboring exons, whereas other introns within the same gene showed substantially lower conservation (**Fig. 5F**). Although SE-RIs harbored more single-nucleotide polymorphisms (SNPs) than control introns, these variants exhibited significantly lower minor allele frequencies (**Fig. 5G, H**). Thus, sequence variants within SE-RIs tend to remain rare in the human population, consistent with the evolutionary constraints suggested by their high phylogenetic conservation. Together with their increased sequence conservation, this observation is consistent with stronger selective constraints acting on SE-RIs. Notably, the ultra-conserved SE-RIs generally lacked most of the features typically associated with SE-RIs, including shorter intron length, weaker splice sites, and elevated GC content (**Fig. 5I**). Thus, ultra-conserved SE-RIs appear to constitute a distinct class, suggesting that different features may contribute to the retention of different subsets of SE-RIs.

Collectively, these analyses reveal that SE-RIs stand out from the other introns in the same genes in several characteristics that could be associated with their accumulation in RNA–protein condensates. The ultra-conserved subgroup lacks several features characteristic of the broader SE-RI population, highlighting the heterogeneity of these introns and suggesting that distinct mechanisms may contribute to their retention and accumulation in nuclear speckles.

### Splicing-related RNA-binding proteins preferentially bind SE-RIs

To assess the association of RNA-binding proteins (RBPs) with the SE-RIs, we integrated public enhanced UV crosslinking and immunoprecipitation sequencing (eCLIP) data (Van Nostrand *et al*, 2020). Binding sites of several RBPs were enriched within SE-RIs compared to other introns within the same genes, including the core splicing factors SF3B1 and U2AF1, as well as two SR proteins (SRSF1, SRSF7; **Fig. 6A**). For instance, the SE-RI in *ATXN2L* showed prominent binding by SF3B4, a core component of the U2 snRNP, and the splicing regulator RBFOX2 (**Fig. 6B**). The enrichment of core splicing factors suggests that processing of SE-IRs is delayed after initial spliceosomal engagement.

**Figure 6.**
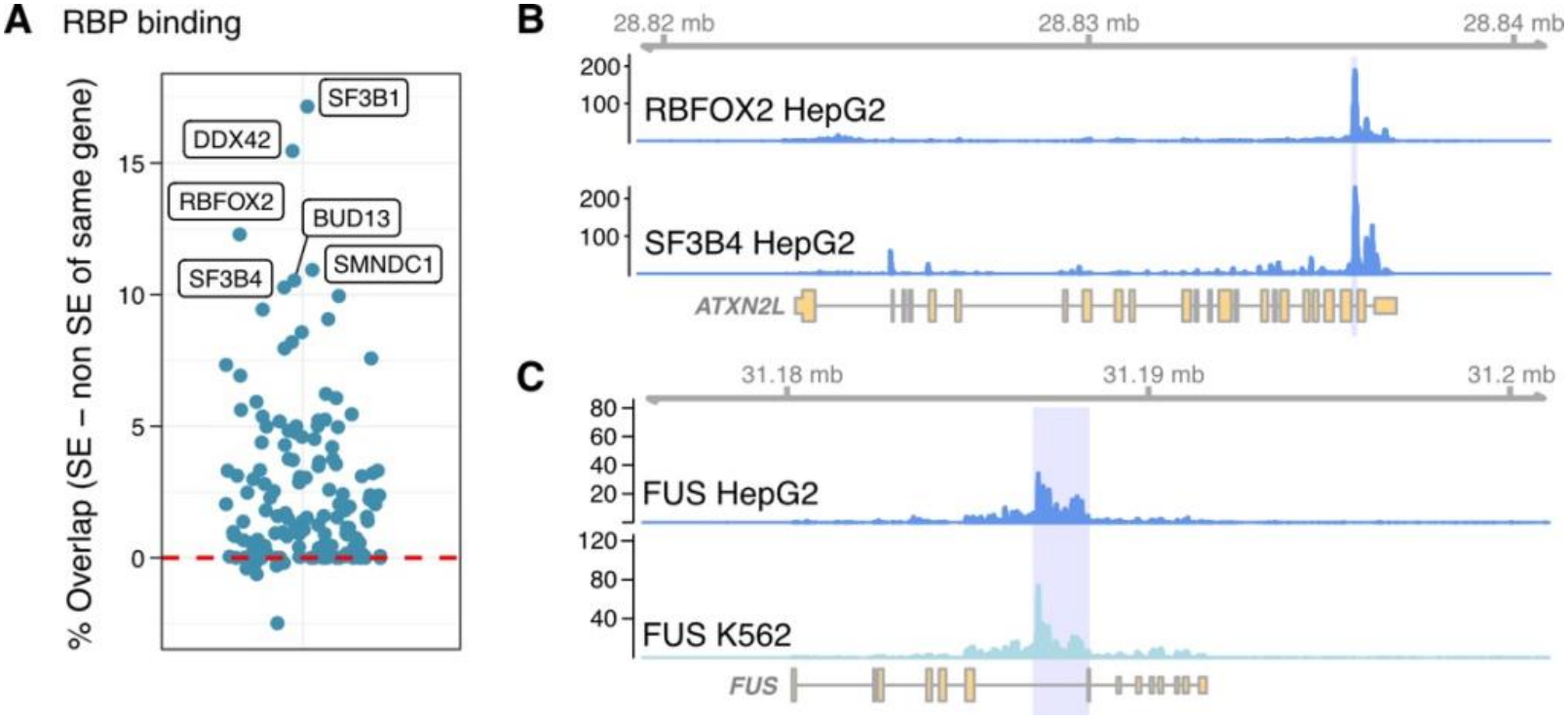
SE-RIs are preferentially bound by splicing-related RNA-binding proteins. **(A)** RNA-binding protein (RBP) binding to SE-RIs over other introns of same genes based on ENCODE eCLIP data (Van Nostrand *et al*., 2020). **(B)** Binding of RBFOX2 and SF3B4 (both in HepG2) to SE-RI in *ATXN2L*. **(C)** Binding of FUS (in HepG2 and K562) to SE-RI in its own RNA.

Several SE-RIs occur within transcripts encoding RBPs themselves. One example is *FUS*, which contains a highly conserved SE-RI and encodes an RBP involved in RNA processing. Examination of eCLIP data revealed preferential binding of FUS to the SE-RI within its own transcript, indicating potential autoregulation (**Fig. 6C**). Consistently, it was recently shown that *FUS* intron retention isoforms accumulate in RNA–protein condensates, thereby regulating *FUS* alternative splicing (Huang *et al*, 2025).

Together, these analyses reveal that SE-RIs are associated with several splicing-related RBPs, including core spliceosomal components, and identify potential autoregulatory interactions involving retained introns in RBP-encoding transcripts. Combined with their delayed splicing kinetics and association with nuclear speckles, these findings suggest that at least a subset of SE-RIs may persist in a spliceosome-associated but incompletely processed state.

### Conventional RNA extraction misses hypoxia-induced changes in intron retention

We have previously shown that nuclear speckles partially disperse under hypoxia in endothelial cells (de Oliveira Freitas Machado *et al*., 2023). These changes are caused by hyperphosphorylation of nuclear speckle components, which reduces the cohesive properties of this nuclear condensate (McIntyre *et al*, 2025). Having established a strong accumulation of nuclear speckle-related SE-RIs in nuclear speckles in endothelial cells, we investigated whether this RNA network changes in response to hypoxia stress. For this, we exposed HUVEC to acute hypoxia (0.2% O₂) for 24 h and compared their transcriptomes with cells maintained under normoxic conditions (21% O₂), using RNA extracted with and without heating.

We first characterized the transcriptional response to hypoxia. Differential gene expression analysis of the control samples identified 1,490 significantly differentially expressed genes (|log₂FC| > 1, adjusted *p* value < 0.05), including established hypoxia response genes (**Fig. S2A**). These genes were enriched for biological processes related to blood vessel morphogenesis and angiogenesis, consistent with the physiological response of endothelial cells to reduced oxygen availability (**Fig. S2B**). Hypoxia also induced widespread alterations in alternative splicing, with 1,707 significantly changed splicing events (probability of change > 0.9, |ΔPSI| > 5%). These were dominated by cassette exon events (581) and multi-exon-spanning events (464; **Fig. 7A**), consistent with previous observations (de Oliveira Freitas Machado *et al*., 2023; Weigand *et al*., 2012). Thus, hypoxia induces extensive changes in both gene expression and splicing in HUVEC.

**Figure 7.**
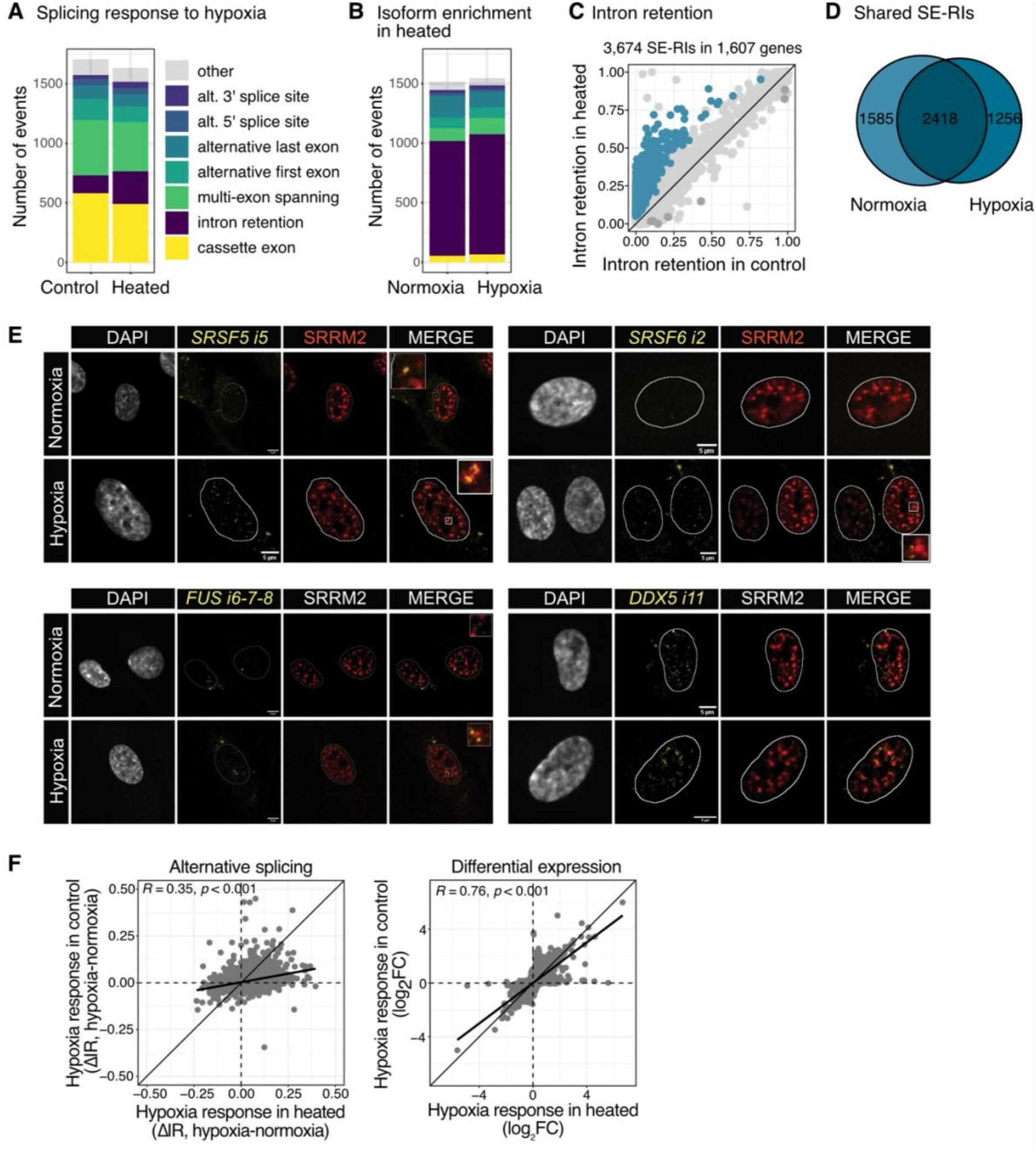
Conventional RNA extraction misses hypoxia-induced changes in intron retention. **(A)** Alternative splicing response (MAJIQ) to hypoxia in heated and unheated fraction (difference in relative isoform abundance [ΔPSI] > 5%, probability [P] > 0.9). **(B)** Alternative splicing events (MAJIQ) that differ significantly between heated and control samples (difference in relative isoform abundance [ΔPSI] > 5%, probability [P] > 0.9). **(C)** 3,674 SE-RIs are significantly enriched in hypoxic HUVEC in heated over control samples (absolute difference in IR [|ΔIR|| ≥ 0.05, IRFinder-S). **(D)** Overlap of SE-RIs detected in HUVEC in normoxia (*n*=4,003) and hypoxia (*n*=3,674). **(E)** RNA-FISH for SE-RIs in *SRSF5* (intron 5), *SRSF6* (intron 2), *FUS* (introns 6–8) and *DDX5* (intron 11), combined with IF staining for SRRM2 in HUVEC in normoxia and hypoxia. **(F)** Comparison of hypoxia response in intron retention (left) and differential gene expression (right) detected in heated vs. control fraction. Pearson correlation coefficient and associated *p* value are given.

At first glance, the heated samples supported a similar splicing response to hypoxia, with comparable numbers of significantly changed splicing events between normoxia and hypoxia (**Fig. 7A**). However, while most alternative splicing categories showed similar numbers of changes, the proportion of intron retention events nearly doubled in the heated samples (**Fig. 7A**). To explore this further, we characterized the semi-extractable transcript isoforms by comparing heated over control samples from the hypoxia condition. Similar to the observations under normal conditions (normoxia), intron retention emerged as the predominant splicing event associated with RNA semi-extractability, with 3,647 SE-RIs showing significantly increased recovery upon heating (**Fig. 7B, C**). The SE-RIs detected in normoxia and hypoxia largely overlapped (**Fig. 7D**), indicating intron retention remains a hallmark of semi-extractable RNAs in HUVEC under hypoxic conditions.

Using RNA-FISH combined with SRRM2 IF, we visualized the subcellular localization of selected SE-RIs in HUVEC under normoxia and hypoxia (**Fig. 7E, S2C**). *SRSF5* intron 5 localized to the periphery of nuclear speckles. Quantification of the foci suggested that their number decreases in hypoxia. Foci of the hypoxia-regulated SE-RI *SRSF6* intron 2 strongly increased in hypoxia and also localized to the speckle periphery. In contrast, *FUS* introns 6/7 foci were close to, but did not co-localize with nuclear speckles, in line with a recent report (Huang *et al*., 2025), and their numbers did not change in hypoxia. Finally, *DDX5* foci completely co-localized with nuclear speckles as shown previously (Barutcu *et al*., 2022) and their numbers remained similar in hypoxia. These observations suggest that SE-RI-containing RNAs occupy distinct positions within, around or near nuclear speckles.

Given the pronounced semi-extractability of intron-containing transcripts under both normoxia and hypoxia, we asked to what extent conventional RNA extraction adequately captures the transcriptomic response to hypoxia. At the gene level, hypoxia-induced expression changes were strongly correlated between heated and unheated samples (*R* = 0.76; **Fig. 7F**, right panel), indicating that the overall gene expression response was largely captured irrespective of the extraction conditions. Notable examples for hypoxia-regulated SE-RNAs were *NEAT1*, *MIR503HG*, *AHSA2P*, *MIRLET7BHG*, *PVT*, *FTX* and *SUZ12P1*, which we validated by RT-qPCR (**Fig. S2D**). In contrast, *VEGFA* is clearly induced by hypoxia but not semi-extractable (**Fig. S2E**).

Strikingly, however, hypoxia-induced changes in intron retention showed a substantially weaker correlation between the two extraction conditions (*R* = 0.35; **Fig. 7F**, left panel). Together with the increased number of differential intron retention events detected in heated, samples this observation reveals that conventional RNA extraction, while largely capturing hypoxia-induced changes in gene expression, substantially underestimates the accompanying changes in intron retention. Recovery of semi-extractable RNAs is therefore critical to obtaining a comprehensive view of the splicing response to hypoxia.

### A subset of hypoxia-regulated introns are only visible after heating

Given that heating uncovered widespread intron retention, we asked whether certain splicing responses to hypoxia are only visible in the heated samples. Indeed, we found 51 introns with a significant increase in retention in hypoxia that was exclusively detected in the heated samples. We refer to these introns as SE-exclusive hypoxia-regulated introns. Integration with APEX2-seq (Barutcu *et al*., 2022) and ARTR-seq (Wu *et al*., 2024) data showed a clear association with nuclear speckles (**Fig. 8A**). Regarding nuclear proximity of the encoding genes according to RD-SPRITE data (Bhat *et al*., 2024), 7.8% of genes containing SE-exclusive hypoxia-regulated introns overlapped nuclear speckle hubs, compared with 3.4% of other SE-RI genes and 1.7% of other genes (**Fig. 8B**). Together, these analyses suggest that SE-exclusive hypoxia-regulated may exhibit an even more pronounced association with nuclear speckles.

**Figure 8.**
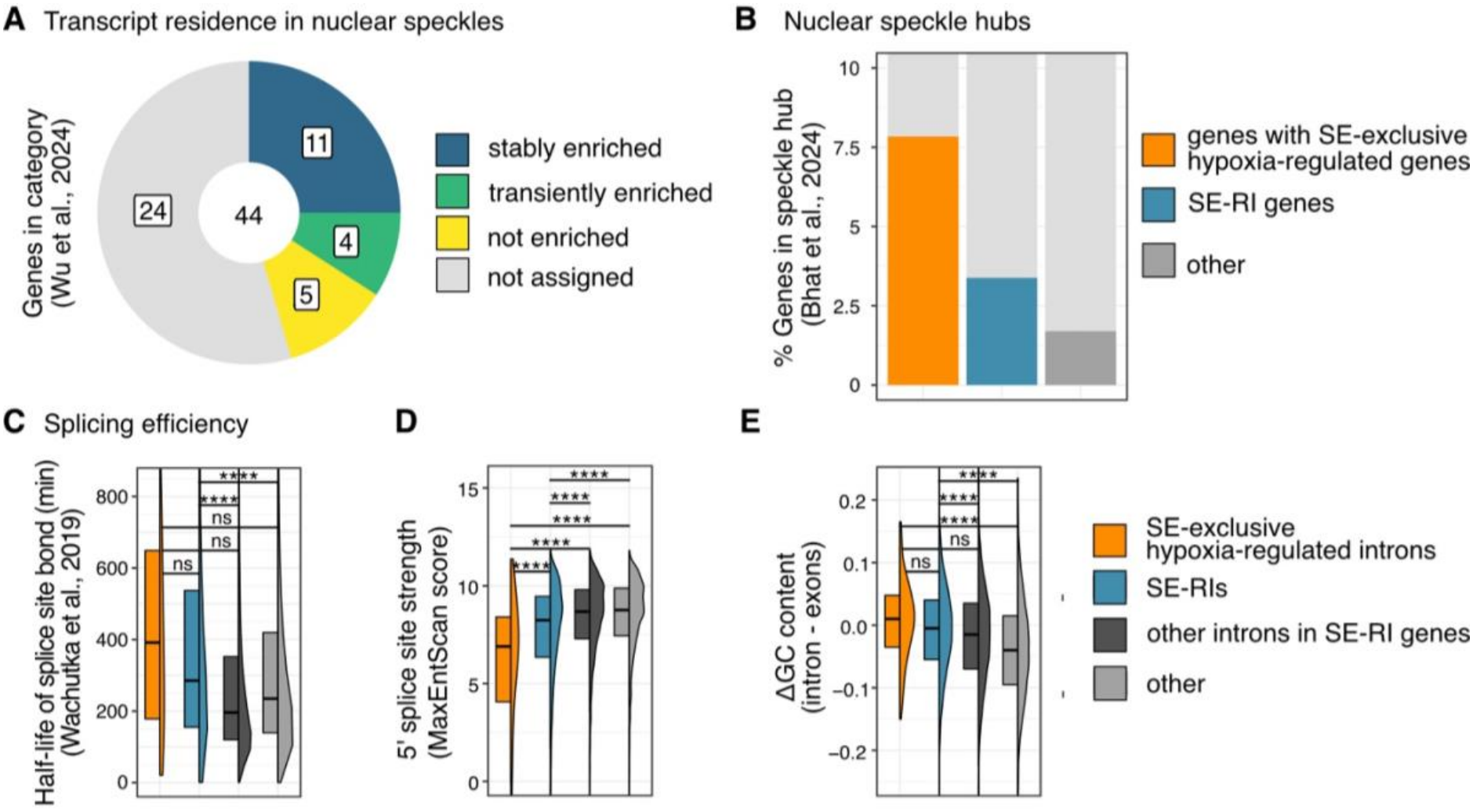
SE-exclusive hypoxia-responsive introns are associated with nuclear speckles and slow splicing. **(A)** Number of SE-exclusive hypoxia-responsive introns in genes categorized as stably, transiently and not nuclear speckle-enriched by ARTR-seq (Wu *et al*., 2024). **(B)** Fraction of genes with SE-exclusive hypoxia-responsive introns in nuclear speckle hubs defined by RD-SPRITE (Bhat *et al*., 2024). **(C)** Splicing efficiency measured as half-life of splice site bonds from TT-seq data (Wachutka *et al*., 2019) for SE-exclusive hypoxia-responsive introns (orange), SE-RIs (blue), other introns in SE-RI genes (dark grey) and introns in other genes (light grey). **(D)** 5’ splice site strength (MaxEntScan score). **(E)** Exon–intron GC architecture measured as ΔGC content of intron and neighboring exons. All significance tests were performed using two-sided ANOVA with Tukey post-hoc test. **** *p* value < 0.0001, ns, not significant.

To further characterize the processing of SE-exclusive hypoxia-regulated, we compared their splicing kinetics from TT-seq data (Wachutka *et al*., 2019). SE-exclusive hypoxia-regulated introns exhibited even slower splicing kinetics (**Fig. 8C**) and significantly weaker splice sites (**Fig. 8D**) than other SE-RIs. This was accompanied by an even more levelled GC content architecture between introns and neighboring exons (**Fig. 8E**).

Notably, while the SE-RI in *SRSF6* showed increased retention in hypoxia (**Fig. S2C, D**), the corresponding SRSF6 protein was also more retained in nuclear speckles (de Oliveira Freitas Machado *et al*., 2023). In contrast, SE-RI *SRSF5* (intron 5) foci were reduced in hypoxia (**Fig. 7F**), and the encoded SRSF5 protein was expulsed from nuclear speckles under these conditions (Okuda *et al*, 2025). Loss of SE-RIs in hypoxia was not unexpected given that nuclear speckles partially dispersed and that cohesion and ability for RNA retention was reduced (McIntyre *et al*., 2025). To determine whether other SE-RIs transcripts show reduced levels we compared heated samples from normoxia and hypoxia (**Fig. 8A**).

Together, these findings identify a distinct subset of SE-exclusive hypoxia-regulated introns characterized by slow splicing, weak splice sites, and preferential association with nuclear speckles. This suggests that introns with particularly slow processing could be preferentially retained in nuclear speckles during cellular stress.

## Discussion

Nuclear speckles can promote splicing and are also associated with transcripts that retain individual introns (Barutcu *et al*., 2022; Bhat *et al*., 2024). In human endothelial cells, we identified a subset of slowly spliced introns that persist in otherwise largely spliced, polyadenylated transcripts and preferentially associate with nuclear speckles. We propose that speckles provide an environment in which these remaining introns can be excised, allowing the transcripts to complete maturation. The preferential recovery of these isoforms after lysate heating suggests that conventional RNA extraction underrepresents this stage of RNA processing.

Two mechanisms could contribute to speckle association of transcripts carrying SE-RIs. The host gene may lie near a speckle, and the retained intron may interact with speckle-associated splicing factors. In our analysis of published spatial maps, genes containing SE-RIs tended to lie closer to nuclear speckles than control genes. This positioning could bring newly synthesized transcripts into contact with speckles. Previous work has shown that speckle proximity can promote cotranscriptional splicing (Bhat *et al*., 2024). A retained intron could help maintain that association through interactions with splicing factors or help establish it after transcription. This possibility is consistent with evidence that unspliced sequence features can promote speckle localization (Wen *et al*., 2026). Our imaging detected signals from selected SE-RIs within nuclear speckles or at their periphery, consistent with previous studies linking speckle association to intron retention and splicing efficiency (Barutcu *et al*., 2022; Wu *et al*., 2024).

What happens to these transcripts after they associate with speckles? In human pluripotent stem cells, Biayna et al. (Biayna *et al*, 2026) showed that some long-lived intron-retaining transcripts accumulate at the speckle periphery and are spliced during mitotic remodeling. This provides a precedent for delayed splicing of speckle-associated transcripts. In endothelial cells, we propose that a subset of SE-RIs is excised while their transcripts remain associated with speckles. Binding of U2AF1, SF3B1, and SF3B4 to SE-RIs suggests that some introns recruit early spliceosomal components and may then progress slowly through assembly or activation. The local availability of spliceosomal components and regulatory factors at speckles could facilitate these later steps. The short length and reduced exon–intron GC contrast of many SE-RIs resemble features of substrates whose splicing is impaired after acute depletion of SON and SRRM2 (Malszycki *et al*, 2026), raising the possibility that some SE-RIs depend on speckle-supported splicing.

Delayed intron excision could regulate when mature mRNA becomes available. Several features typical of SE-RIs are less pronounced in the most highly conserved subgroup, raising the possibility that conserved intronic sequences help control excision. Consistently, it was recently shown that FUS binding to a conserved retained intron in its own transcript provides a candidate mechanism for autoregulation (Huang *et al*., 2025). By modulating intron excision, FUS could tune the production of its own mature mRNA. Prolonged retention could also extend the window during which incompletely processed transcripts are accessible to nuclear RNA quality control. Whether individual SE-RI-containing transcripts complete splicing or are cleared by nuclear surveillance remains an open question.

Under acute hypoxia, lysate heating revealed more than twice as many changes in intron retention as conventional extraction, despite broadly similar gene expression responses. This extends previous work showing that hypoxia-induced SRSF6 downregulation promotes exon skipping and triggers nuclear speckle dispersal in endothelial cells (de Oliveira Freitas Machado *et al*., 2023). It also complements evidence that *MALAT1* promotes SRSF1 condensation and regulates hypoxia-responsive splicing near speckles (Song *et al*., 2026). Introns with increased retention in heated hypoxic samples had weaker splice sites and were particularly slow to splice in our analysis of published TT-seq data (Wachutka *et al*., 2019). This suggests that introns already prone to delayed excision may be especially sensitive to hypoxia. Their increased recovery could reflect changes in retained isoform abundance, extractability, or both. Tracking the same isoforms during hypoxia and reoxygenation could reveal how speckle association, intron excision, and transcript fate change as cells respond to and recover from stress.

## Material and Methods

### Cell culture and hypoxia treatments

The HUVEC-TERT2 cell line has an ectopic expression of hTERT (human telomerase reverse transcriptase) that allows these cells to divide for a longer time before entering senescence and was used here to decrease batch differences. HUVEC-TERT2 cells were cultured in pre-coated plates (0.1% gelatin-PBS, Sigma Aldrich) in endothelial basal media (Lonza, Basel, Switzerland) supplemented with EGM Single Quots (Lonza, Basel, Switzerland) and 10% (v/v) fetal bovine serum. For hypoxia treatment, cells were either grown in normoxic conditions (37°C, 21% O_2_, 5% CO_2_) or incubated and harvested in a hypoxia station (4 h or 24 h, 37°C, 0.2% O_2_, 5% CO_2_; HypoxyLab, Oxford Optronics).

### RNA isolation, reverse transcription (RT), RT-PCR and quantitative PCR (qPCR)

Cells were harvested and resuspended in TRIzol (Thermo Fisher Scientific). For the poly(A)+ experiment, 20 ng ERCC spike-ins were added to the TRIzol as internal controls, to avoid a potential normalization bias through the heating step. RNA was extracted according to the manufacturer’s instructions, treated with TURBO DNase (Thermo Fisher Scientific) for 30 min at 37°C to remove genomic DNA and subsequently purified. To obtain semi-extractable RNAs, the TRIzol samples were split, and one half was heated for 10 min at 55°C prior to RNA extraction. 1–2 µg of RNA was reverse transcribed into cDNA using the Superscript III kit (Life Technologies) with 10 mM dNTP Mix (Thermo Fisher Scientific) and a mixture of oligo d(T)_18_ and random hexamers (Sigma Aldrich). For qPCR, primers were selected using Primer-BLAST (https://www.ncbi.nlm.nih.gov/tools/primer-blast/). qPCRs were performed using cDNA (1:8 dilution) and the ORA SEE qPCR Green ROX L kit (highQu) on a PicoReal 96 machine (Thermo Fisher Scientific).

### RNA-seq and differential gene expression analyses

For RNA-seq, 5 µg of total RNA were subjected to rRNA-depletion or poly(A)+ selection and libraries were prepared by Novogene (Cambridge). Libraries were sequenced on an Illumina HiSeq 4000 machine (paired-end 150 nucleotide reads, 50 million reads, 3 replicates per condition). To avoid intron retention from influencing the gene expression estimates, we modified GENCODE gene annotation (version 38) and remove all exons or parts of exons that overlapped with retained introns in our analyses. We additionally removed all transcripts for which the transcript type does not match the corresponding gene, such as non-coding transcript isoforms of protein-coding genes.

RNA-seq reads were mapped against the human genome (version hg38) with GENCODE gene annotation using STAR (v2.6.1d) (Dobin *et al*, 2013) with the following parameters: STAR \ --runMode alignReads --outSAMattributes All --outSAMtype BAM SortedByCoordinate --outFilterMismatchNmax 999 --outFilterMultimapNmax 1 --outFilterMismatchNoverLmax 0.04.

Reads were counted into exons of genes using htseq-count (Anders *et al*, 2015) with default parameters and the count tables were used as input for differential gene expression analyses with DESeq2 (version 1.22.2) (Love *et al*, 2014). Genes with an adjusted *p* value <0.05 and an absolute fold change >1.5-fold were considered significant. Coverage tracks were created for each BAM file using bamCoverage (version 3.5.1) at single nucleotide resolution (--binSize 1), strand-specific (--filterRNAstrand) and with CPM normalization (--normalizeUsing CPM).

### Identification of differentially enriched splicing and intron retention events

Alternative splicing analysis was performed using MAJIQ (Aicher *et al*., 2026). In brief, majiq build was used for the identification of local splicing variations (LSVs), majiq deltapsi for the computation of PSI (percent selected index) values in experimental conditions as well as ΔPSI values between experimental conditions. Voila modulize was used for the reconstruction of binary alternative splicing events from either a single LSV (e.g. intron retention events) or two LSVs (e.g. cassette exon events). An alternative splicing event was considered as differentially enriched if: (i) at least for one LSV the two involved junctions have a probability of at least 90% that the change was at least 0.05 (P(|ΔPSI| ≥ 0.05) ≥ 0.9), (ii) the junctions of all LSVs have a change of at least 0.05 (|ΔPSI| | ≥ 0.1), (iii) the two junctions of each LSV are regulated in opposite directions and (iv) the less regulated junction of each LSV has a change (ΔPSI) that covers at least 50% of the change of the more regulated junction.

For the detailed analysis of intron retention events IRFinder-S (version 2.0.1) (Lorenzi *et al*., 2021) was run in 3 steps. First, a reference was built using BuildRefProcess in combination with the human GENCODE gene annotation (version 38) and genome assembly (GRCh38). Next, intron retention events were quantified in individual samples using the BAM mode. Finally, intron retention events were tested for significant changes between experimental conditions using the deseq mode. In total, four pairwise comparisons were conducted.

As IRFinder-S reports overlapping introns within as well as between comparisons, a cleanup step was necessary. In the first step, for each comparison overlapping introns were merged and the IR level of the most significant intron (lowest reported adjusted *p* value) used as representative. Yet still partial or multiple overlaps between the four pairwise comparisons existed which were subsequently removed.

To quantify intron retention in APEX2-seq datasets from (Barutcu *et al*., 2022), a coverage-based quantification was used. At first, the mean RNA-seq coverage signal in the intron itself as well as in the last 20 nt of the upstream and first 20 nt of the downstream exon is computed. Subsequently, the signal from the intron is divided by the average signal from the two exonic regions, resulting in an IR level that ranges from 0 (intron perfectly spliced out) to 1 (intron fully retained). In rare cases, such as introns harboring small non-coding RNAs, the IR level may exceed 1. In this case, the IR level is set to 1. Intron retention events were considered as differentially enriched if the adjusted *p* value is ≤ 0.05 and the difference in IR (ΔIR) is at least 0.05 (|ΔIR| ≥ 0.05). Introns enriched in the comparison of heated against control samples were considered as semi-extractable.

### Characterization and analysis of semi-extractable introns

Functional enrichment analysis was performed for transcripts harboring semi-extractable introns using R/Bioconductor package clusterProfiler (version 4.2.2) (Xu *et al*, 2024). The background set for the analysis was made up by transcripts with an average TPM value across all samples of at least 1. An adjusted *p* value cutoff of 0.05 was used to define a Gene Ontology term as enriched.

For further characterization of the semi-extractable introns, two sets of control introns that showed no retention in our data were defined. For this purpose, the function intronicParts of the R/Bioconductor package GenomicFeatures (version 1.45.2) (Lawrence *et al*, 2013) was used to extract all intronic regions of a transcript. The first set contains introns in transcripts that harbor at least one semi-extractable intron, while the second set includes non-SE RIs within transcripts harboring no semi-extractable introns. For the introns in both sets, a coverage-based quantification was applied, which is based on the merged coverage of all samples and defined non-SE RIs as control introns. It was ensured that the flanking exonic regions of the intron had sufficient coverage.

Speckle proximity scores were taken from (Bhat *et al*., 2024) using the maximum score of the regions overlapping with each intron. Overlaps were computed using the findOverlaps function from the GenomicRanges package. Nuclear speckle hubs were taken from Supplementary Table 2 of the same paper and similarly overlapped to introns. The strength of 5’ and 3’ splice sites was compared between semi-extractable introns and the control introns using the function calculateMaxEntScanScore of the R/Bioconductor package VarCon (version 1.2.0). For the GC content, the function alphabetFrequency of the R/Bioconductor package Biostrings (version 2.61.2) was used. The ΔGC content was calculated by subtracting the mean GC content of the neighboring 100nt both sides into the neighboring exons from the mean GC content of the first and last 100 nt of an intron. The repeat content of introns was calculated as percent coverage using a list of repeats from RepeatMasker. Sequence conservation was calculated using PhastCons scores (Siepel *et al*., 2005) from the R package phastCons100way.UCSC.hg38, which compares the sequence similarity of the human genome to those of 100 other vertebrate species. The mean score for each intron was computed using the function gscores of the package GenomicScores. PUNDs (predicted transcripts that undergo nuclear degradation) were taken from (Ietswaart *et al*., 2024).

For the coverage of introns with single nucleotide polymorphisms (SNPs), the minor allele frequency (MAF) scores from release 2.1 of the Genome Aggregation Database (gnomAD) (Guez *et al*, 2026) was used. The allele frequency of an intron is the mean of the minor allele frequencies (MAFs) of all SNPs occurring in that intron.

The half-life of splice site bonds (splicing timing) was taken from (Wachutka *et al*., 2019), where half-lives for many splice sites were calculated.

Differences in these features were tested for significance using one-way analysis of variance (ANOVA) with a Tukey’s honestly significant difference (HSD) post-hoc test.

For the overlap of the top-scorers of each feature, the top 2% of introns with the highest values for each feature were used.

### Quantification and analysis of APEX2-seq data

The BAM files of pre-pulldown and pulldown samples were subset with a BED file containing the semi-extractable introns extended by +/- 20 nt using samtools (version 1.6). In the next step, bamCoverage (version 3.5.1) was used to create coverage tracks in BigWig format at single nucleotide resolution (--binSize 1). For each sample, SE-RIs were quantified using our coverage-based quantification, where only introns were considered for quantification when the average signal of the flanking exonic regions was at least 5. This step ensured a sufficient signal for the quantification of IR. In the next step, the IR of replicates were averaged and the enrichment of introns for a given marker calculated as the difference in IR (ΔIR) between pulldown and pre-pulldown samples.

To identify sets of semi-extractable introns showing either strong or weak enrichment for nuclear speckle markers, we performed *k*-means clustering with *k*=10 clusters based on the ΔIR values computed for the three nuclear speckle markers SRSF1, SRSF7 and RNPS1. If no quantification of ΔIR was available for introns, they were set to 0 before clustering. Resulting clusters were ordered from high to low enrichment for the nuclear speckle markers.

### Quantification of RBP binding

RBP binding data was downloaded in the form of eCLIP peaks and coverage tracks from ENCODE for 145 RBPs (only K562) (Van Nostrand *et al*., 2020). The overlap to introns was calculated by counting the number of introns per set overlapping to at least one RBP peak. This number was divided by the total number of introns in the respective set. Finally, a delta between SE and control introns was calculated by subtracting their scores. Coverage plots were created using the R package Gviz (Hahne & Ivanek, 2016).

### RNA fluorescence *in situ* hybridization and immunofluorescence (FISH-IF)

For FISH-IF experiments, 12-mm coverslips were placed inside 10-cm plates used for the experiments. After removing the medium and washing the cells with 1X PBS, the coverslips were transferred to 24-well plates. Cells were fixed with 4% PFA in PBS for 15 min, washed with PBS and permeabilized with 70% ethanol for 1 h. FISH was performed using Stellaris probes and buffers (LG Biosearch Technologies) following the manufacturer’s protocol. Coverslips were washed with Stellaris Wash Buffer A, placed in a humidified chamber and hybridized for 16 h at 37°C in the dark with gene-specific FISH probes (BioCat) and anti-SRRM2 antibody (Abcam) as nuclear speckle marker, both diluted 1:100 in Stellaris hybridization buffer. After hybridization, the coverslips were incubated with Stellaris Wash Buffer A containing the secondary antibody (donkey a-mouse coupled to Alexa Fluor 555, Abcam) in a 1:500 dilution for 30 min at 37°C. DNA was stained with Hoechst 33342 (Sigma Aldrich) at a final concentration of 5 µg/ml in Washbuffer A for 30 min at 37 °C and then the coverslips were washed with Wash Buffer B, dried for 15 min and mounted onto glass slides using ProLong Diamond Antifade Mountant (Invitrogen).

### Image acquisition and quantification

Images were acquired with a confocal laser-scanning microscope (LSM780; ZEISS) with a Plan-Apochromat 63x 1.4 NA oil differential interference contrast objective using the Zen 2012 software (black edition; 8.0.5.273; ZEISS). Fluorescence signal was detected with an Argon laser (GFP – 488 nm, Qasar 570 – 561 nm and Qasar 670 – 647 nm). Images from the same experiment were acquired on the same day with the same settings for all conditions. Line scans were performed by drawing a straight line across the nucleus, without crossing the nucleolus. Fluorescence intensity per pixel in the line area was acquired using the “Plot Profile” tool. Images were analyzed using Fiji (Schindelin *et al*, 2012). Pictures were cropped with the Image crop function and scale bars were added. For fluorescence quantification, the Hoechst channel was used to acquire a threshold image (“Threshold Li”) and the “Particle analyzer” plug-in from the Biovoxxel toolbox (https://imagej.net/BioVoxxel_Toolbox) was used to obtain the nuclear regions of interest (ROI). Fluorescence was quantified using the ‘integrated density value’ (mean gray value per pixel x area). Data were plotted using R and conditions were compared using a two-tailed unpaired Student’s *t*-test.

## Data availability

All generated sequencing data will be available in NCBI Gene Expression Omnibus (GEO) upon publication.

## Acknowledgements

We thank all members of the Zarnack and Müller-McNicoll labs for fruitful discussions and ongoing support. We thank Julian König for discussions and writing support. We are grateful for the ongoing support from members of the TRR267 especially the spokespersons Stefanie Dimmeler and Stefan Engelhardt. We also acknowledge excellent support from the FCAM light microscopy facility and Ingo Ebersberger for the usage of the compute cluster.

## Supplementary Figures

**Figure S1.**
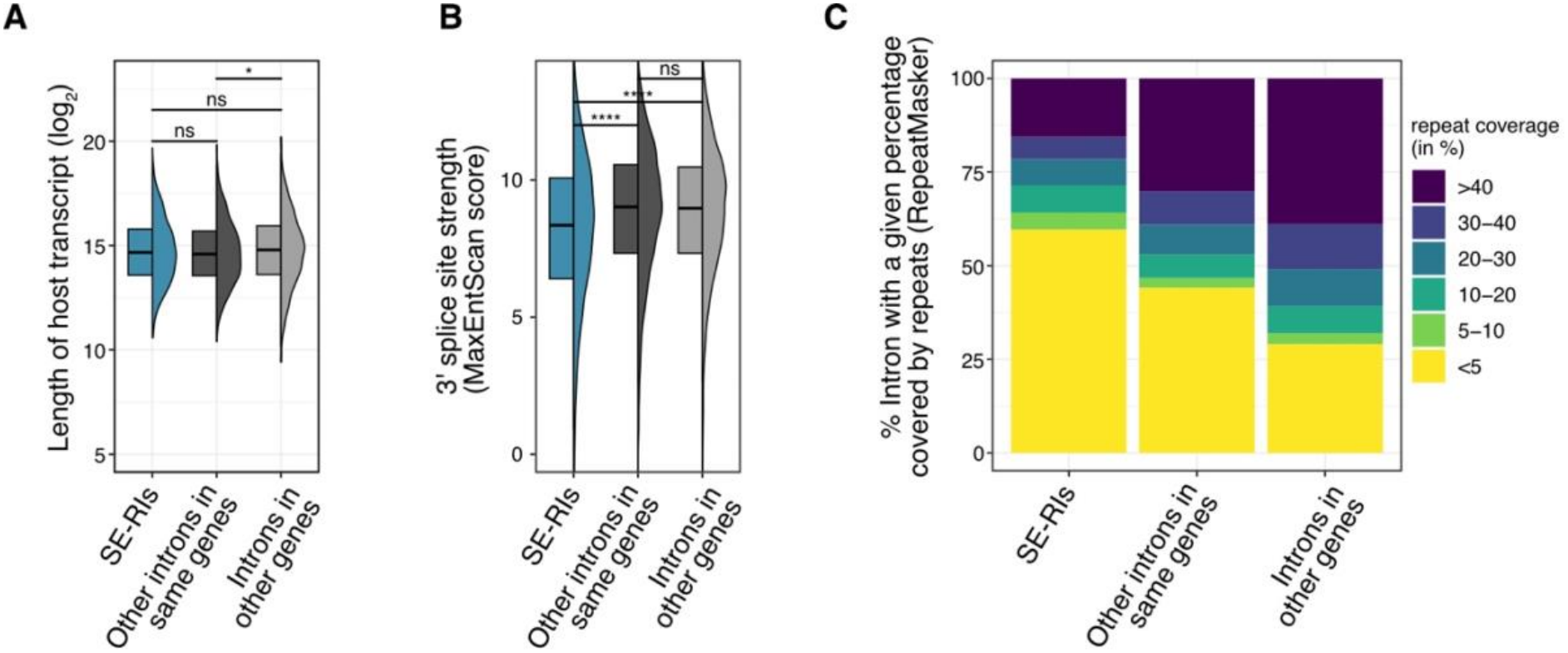
SE-RIs exhibit distinct sequence features. Related to Figure 5. **(A)** Length (nt, log_2_) of host transcripts harboring SE-RIs (blue), other introns in the same genes (dark grey), and introns in other genes (light grey). **(B)** 3’ splice site strength (MaxEntScan score). **(C)** Repeat content. Stacked barchart shows percentage of introns that are covered by repeats (RepeatMasker) to a certain percentage (see color legend). All significance tests were performed using two-sided ANOVA with Tukey post-hoc test. * *p* value < 0.05, **** *p* value < 0.0001, ns, not significant.

**Figure S2.**
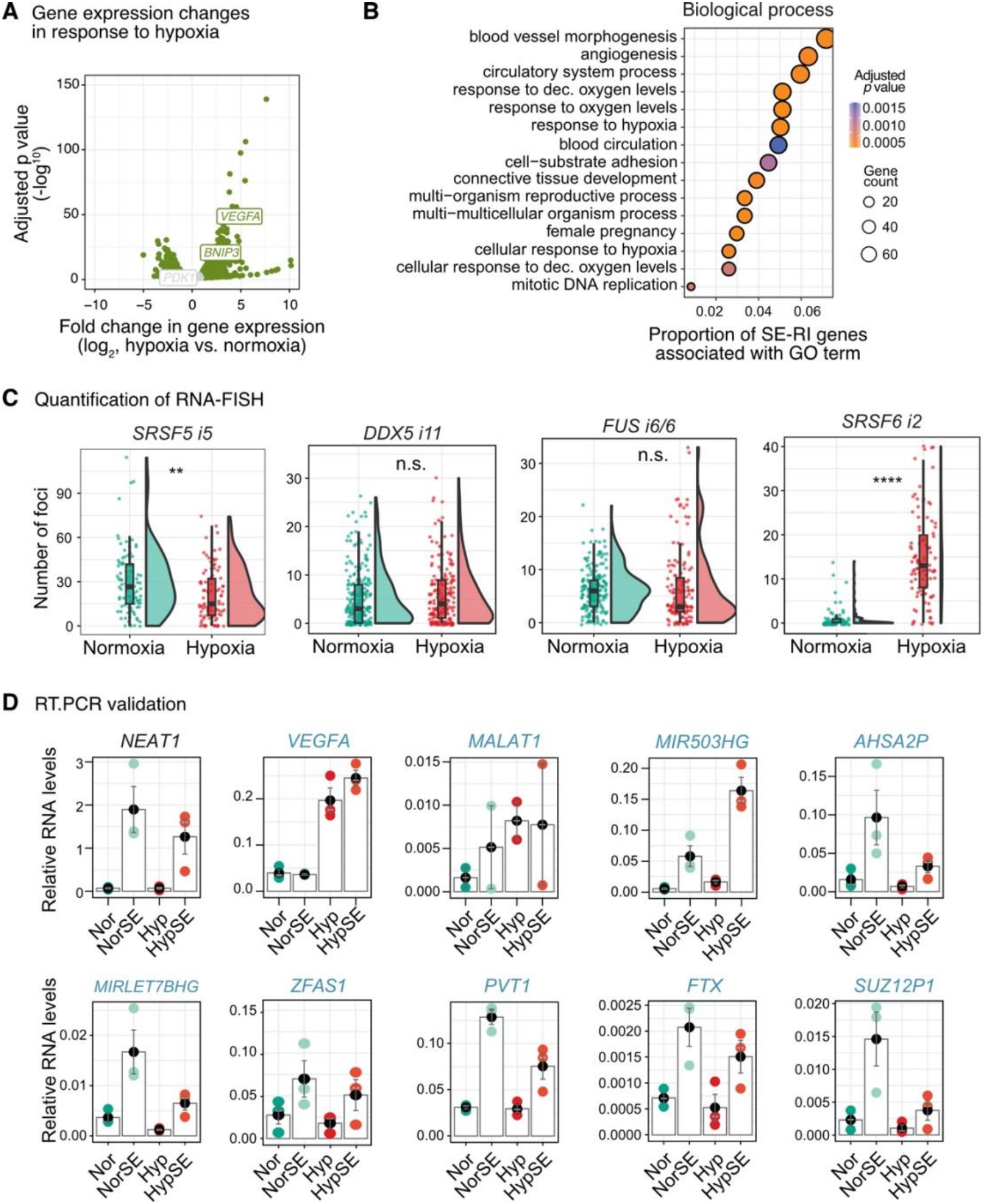
SE-RNAs and SE-IRs change in response to hypoxia. Related to Figure 7. **(A)** Volcano plot shows genes significantly changing in response to hypoxia in control samples (log_2_-transformed fold change [log2FC] > 1, adjusted *p* value < 0.05). Selected known hypoxia response genes are labelled. **(B)** Gene Ontology (GO) analysis shows enrichment of biological processes for differentially regulated genes upon hypoxia (A). Dot size and color indicate number of genes associated with each GO term and adjusted *p* value, respectively. (C) Quantification of foci for RNA-FISH experiments shown in Fig. 7E. **(D)** RT-PCR for one soluble RNA (*VEGFA*, black) and nine SE-RNAs (turquois) in heated and control poly(A)+ RNA samples from HUVEC in normoxia and hypoxia. Data are shown as mean and standard deviation (*n*=3 biological replicates).

## References

1. Aicher JK, Slaff B, Jewell S, Gazzara MR, Bhoj EJK, Barash Y (2026) MAJIQ V3: Scalable and accurate RNA splicing analysis with splicegraph algebra and improved intron retention modeling. NAR Genom Bioinform 8: lqag126

2. Anders S, Pyl PT, Huber W (2015) HTSeq--a Python framework to work with high-throughput sequencing data. Bioinformatics 31: 166–169

3. Barutcu AR, Wu M, Braunschweig U, Dyakov BJA, Luo Z, Turner KM, Durbic T, Lin ZY, Weatheritt RJ, Maass PG et al (2022) Systematic mapping of nuclear domain-associated transcripts reveals speckles and lamina as hubs of functionally distinct retained introns. Mol Cell 82: 1035–1052.e1039

4. Bhat P, Chow A, Emert B, Ettlin O, Quinodoz SA, Strehle M, Takei Y, Burr A, Goronzy IN, Chen AW et al (2024) Genome organization around nuclear speckles drives mRNA splicing efficiency. Nature 629: 1165–1173

5. Biayna J, Baranovskii A, Chaudhuri A, Paladin M, Erdem B, Keller LE, Barutcu AR, Dimmeler S, Marsico A, Dumbović G (2026) The periphery of nuclear speckles defines a spatially and temporally regulated compartment of long-lived intron-retained RNAs that resolves during mitosis. Nat Cell Biol 28: 1857–1874

6. Chen Y, Zhang Y, Wang Y, Zhang L, Brinkman EK, Adam SA, Goldman R, van Steensel B, Ma J, Belmont AS (2018) Mapping 3D genome organization relative to nuclear compartments using TSA-Seq as a cytological ruler. J Cell Biol 217: 4025–4048

7. Chin Sang C, Upadhyay S, Nosella ML, Forman-Kay JD, Lee HO (2026) The dynamic and heterogeneous composition of biomolecular condensates and its functional relevance. Nat Rev Mol Cell Biol 27: 278–296

8. Chujo T, Yamazaki T, Kawaguchi T, Kurosaka S, Takumi T, Nakagawa S, Hirose T (2017) Unusual semi-extractability as a hallmark of nuclear body-associated architectural noncoding RNAs. EMBO J 36: 1447–1462

9. de Oliveira Freitas Machado C, Schafranek M, Brüggemann M, Hernandez Canas MC, Keller M, Di Liddo A, Brezski A, Blümel N, Arnold B, Bremm A et al (2023) Poison cassette exon splicing of SRSF6 regulates nuclear speckle dispersal and the response to hypoxia. Nucleic Acids Res 51: 870–890

10. Dobin A, Davis CA, Schlesinger F, Drenkow J, Zaleski C, Jha S, Batut P, Chaisson M, Gingeras TR (2013) STAR: ultrafast universal RNA-seq aligner. Bioinformatics 29: 15–21

11. Faber GP, Nadav-Eliyahu S, Shav-Tal Y (2022) Nuclear speckles - a driving force in gene expression. J Cell Sci 135

12. Farhangmehr S, Braunschweig U, Wu M, Nabeel-Shah S, Brown KR, Fine JL, Moffat J, Blencowe BJ (2026) A genome-wide functional analysis of conserved intronic regions reveals essential roles for speckle-associated retained introns. Cell Rep 45: 117696

13. Guez J, Goodrich JK, Moldovan MA, Chao KR, Kar P, Panchal R, Wilson MW, Laricchia KM, Rohlicek G, Biba D et al (2026) Integrating 730,947 exome sequences with clinical literature improves gene discovery. medRxiv

14. Hahne F, Ivanek R (2016) Visualizing Genomic Data Using Gviz and Bioconductor. Methods Mol Biol 1418: 335–351

15. Huang WP, Kumar V, Yap K, An H, John SJ, Hodgson RE, Avila AS, Day E, Ellis BCS, Chung TH et al (2025) M6A-dependent RNA condensation underlies FUS autoregulation and can be harnessed for ALS therapy development. Sci Adv 11: eadx1357

16. Ietswaart R, Smalec BM, Xu A, Choquet K, McShane E, Jowhar ZM, Guegler CK, Baxter-Koenigs AR, West ER, Fu BXH et al (2024) Genome-wide quantification of RNA flow across subcellular compartments reveals determinants of the mammalian transcript life cycle. Mol Cell 84: 2765–2784 e2716

17. Ilık IA, Aktaş T (2022) Nuclear speckles: dynamic hubs of gene expression regulation. FEBS J 289: 7234–7245

18. Ilik IA, Malszycki M, Lübke AK, Schade C, Meierhofer D, Aktaş T (2020) SON and SRRM2 are essential for nuclear speckle formation. Elife 9

19. Ingram HB, Fox AH (2024) Unveiling the intricacies of paraspeckle formation and function. Curr Opin Cell Biol 90: 102399

20. Lawrence M, Huber W, Pages H, Aboyoun P, Carlson M, Gentleman R, Morgan MT, Carey VJ (2013) Software for computing and annotating genomic ranges. PLoS Comput Biol 9: e1003118

21. Lorenzi C, Barriere S, Arnold K, Luco RF, Oldfield AJ, Ritchie W (2021) IRFinder-S: a comprehensive suite to discover and explore intron retention. Genome Biol 22: 307

22. Love MI, Huber W, Anders S (2014) Moderated estimation of fold change and dispersion for RNA-seq data with DESeq2. Genome Biol 15: 550

23. Malszycki M, Martina L, Ilik IA, Salgado Figueroa D, Dasgupta N, Cosar MF, Kim KT, Carraco G, Fauler B, Meierhofer D et al (2026) Nuclear speckles enable processing of RNA from GC-rich isochores. Cell 189: 2024–2039 e2025

24. McIntyre ABR, Tschan AB, Meyer K, Walser S, Rai AK, Fujita K, Pelkmans L (2025) Phosphorylation of a nuclear condensate regulates cohesion and mRNA retention. Nat Commun 16: 390

25. Monteiro JP, Rodor J, Caudrillier A, Scanlon JP, Spiroski AM, Dudnakova T, Pfluger-Muller B, Shmakova A, von Kriegsheim A, Deng L et al (2021) MIR503HG Loss Promotes Endothelial-to-Mesenchymal Transition in Vascular Disease. Circ Res 128: 1173–1190

26. Okuda EK, Kessler LF, Arnold B, Riegger RJ, Hernández Cañás MC, Zebrowska E, Bakisoglu C, Rudigier M, Krost C, Nagasse HY et al (2025) Rapid depletion and super-resolution microscopy reveal dual roles of SRSF5 in coordinating nuclear speckle-paraspeckle crosstalk during cellular stress. Nucleic Acids Res 53

27. Schindelin J, Arganda-Carreras I, Frise E, Kaynig V, Longair M, Pietzsch T, Preibisch S, Rueden C, Saalfeld S, Schmid B et al (2012) Fiji: an open-source platform for biological-image analysis. Nat Methods 9: 676–682

28. Siepel A, Bejerano G, Pedersen JS, Hinrichs AS, Hou M, Rosenbloom K, Clawson H, Spieth J, Hillier LW, Richards S et al (2005) Evolutionarily conserved elements in vertebrate, insect, worm, and yeast genomes. Genome Res 15: 1034–1050

29. Song YJ, Shinn MK, Bangru S, Wang Y, Sun Q, Hao Q, Chaturvedi P, Freier SM, Perez-Pinera P, Nelson ER et al (2026) LncRNA-splicing factor condensates regulate hypoxia-responsive pre-mRNA processing near nuclear speckles. Mol Cell 86: 1061–1080 e1010

30. Tammer L, Hameiri O, Keydar I, Roy VR, Ashkenazy-Titelman A, Custodio N, Sason I, Shayevitch R, Rodriguez-Vaello V, Rino J et al (2022) Gene architecture directs splicing outcome in separate nuclear spatial regions. Mol Cell 82: 1021–1034 e1028

31. Van Nostrand EL, Freese P, Pratt GA, Wang X, Wei X, Xiao R, Blue SM, Chen JY, Cody NAL, Dominguez D et al (2020) A large-scale binding and functional map of human RNA-binding proteins. Nature 583: 711–719

32. Ventura-Gomes A, Sousa-Luis R, Carmo-Fonseca M (2026) Nuclear speckles: New insights into structure and function. Curr Opin Struct Biol 101: 103361

33. Wachutka L, Caizzi L, Gagneur J, Cramer P (2019) Global donor and acceptor splicing site kinetics in human cells. Elife 8

34. Weigand JE, Boeckel JN, Gellert P, Dimmeler S (2012) Hypoxia-induced alternative splicing in endothelial cells. PLoS One 7: e42697

35. Wen L, Arias MA, Fan X, Xie J, Paul S, Liao SE, Sobczyk M, Regev O, Fei J (2026) RNA localization to nuclear speckles follows splicing logic. Nucleic Acids Res 54

36. Wu J, Xiao Y, Liu Y, Wen L, Jin C, Liu S, Paul S, He C, Regev O, Fei J (2024) Dynamics of RNA localization to nuclear speckles are connected to splicing efficiency. Sci Adv 10: eadp7727

37. Xu S, Hu E, Cai Y, Xie Z, Luo X, Zhan L, Tang W, Wang Q, Liu B, Wang R et al (2024) Using clusterProfiler to characterize multiomics data. Nat Protoc 19: 3292–3320

38. Zeng C, Chujo T, Hirose T, Hamada M (2023) Landscape of semi-extractable RNAs across five human cell lines. Nucleic Acids Res 51: 7820–7831

